# Chain Length Dependence of poly-Lysine – poly-Uridine Condensate Structure and Properties

**DOI:** 10.64898/2026.12.02.770728

**Authors:** Abdul Wasim, Chantal Nardiello, Julia Petreczky, Hannes Mutschler, Lars V. Schäfer

## Abstract

Poly-lysine (poly-K) – poly-uridine (poly-U) condensates are among the simplest model systems for studying peptide–RNA condensation. Here, we combine experiments with coarse-grained MD simulations to determine how chain length shapes the structural and dynamic properties of poly-K – poly-U condensates. Turbidity measurements show that increasing poly-U chain length at fixed poly-K length enhances condensation, a trend that is captured in the simulations. Simulated condensates with peptide:RNA ratios of 0.5 to 2 show that excess negative charge disrupts condensation more than an equivalent positive charge excess, due to uridine’s larger size than lysine. This charge density difference also drives a mild, chain-length-dependent enrichment of poly-U at the condensate interface. Conformational entropy calculations show greater restriction at the interface than in the bulk, an effect that grows with chain length and is more pronounced for poly-U than poly-K. Free-energy calculations show stronger like-charge repulsion and weaker opposite-charge attraction as chain length increases. This shift in interaction pattern causes shorter chains to form more but shorter-lived inter-chain contacts. Longer chains form fewer contacts that persist longer, sustained by the greater number of alternative contact points between chains already in contact. These results provide residue-to-network-level insight into how chain length tunes poly-K – poly-U condensate structure and properties.

## Introduction

Ribonucleic acid (RNA)–protein condensates are crucial biomolecular assemblies, which regulate fundamental cellular processes, such as RNA processing and translational control,^1,2^ transcriptional control,^3^ homeostasis,^4^ and defence against viral infection through stress granule formation.^5–7^ Pathogens hijack these condensates to infect cells, ^8–10^ and RNA–protein condensates are implicated in cancer and are emerging as therapeutic targets.^11^ Beyond their cellular roles, RNA–protein condensates are hypothesised to have served as proto-cellular compartments in an RNA world,^12,13^ making them central to theories of abiogenesis,^14^ and have recently been shown to catalyse reactions.^15–17^

Recent studies agree that the peptide:RNA ratio primarily governs peptide–RNA condensate formation.^15,18–27^ Without the correct stoichiometry, condensates fail to form; excess RNA added to preformed condensates can even dissolve them.^28^ Multivalent interactions between peptide and RNA further modulate condensate properties,^19,23,26,29^ and the lengths of the components modulate the extent of this multivalency.^21,22,30^

Several studies have examined condensation of poly-lysine, poly-arginine, and arginine/lysine-rich peptides, such as peptides containing (RGG) repeats, with poly-uridine,^18,31–33^ showing that poly-K – poly-U condensates are more dynamic than poly-R – poly-U condensates. ^32^ Recent studies also showed that adding poly-lysine *in vitro* increases ribozyme activity.^15,16^ Thus, poly-K – RNA condensates are discussed as relevant models for pre-DNA life, as such condensates can concentrate ribozymes and increase their activity while remaining dynamic and fluid-like.^15,16^

Here, we focus on a minimal model of poly-K – RNA condensates, using poly-uridine (poly-U) as the RNA component. We systematically characterise condensate structure and properties across a range of poly-K – poly-U systems using a combination of experiments and molecular dynamics (MD) simulations. MD simulations have emerged as a routine method for probing biomolecular condensates across length- and timescales.^34–37^ In this study, we use phase coexistence simulations with the coarse-grained model CALVADOS^25,38^ to investigate condensate properties and structure from the microscopic (molecular) up to the mesoscopic scale.

First, we experimentally varied poly-U length at a fixed poly-K length and at 1:1 RNA:peptide ratio. We observed that condensation tendency increases with poly-U length above 10 nucleotides (nt). These experiments establish the basis for our subsequent CALVADOS-based MD simulations. Simulations with a polydisperse poly-K, matched to the experimentally determined chain-length distribution,^15^ reproduce this trend. Furthermore, we show that monodisperse poly-K with corresponding mean length yields equivalent condensate properties; therefore, we used monodisperse poly-K throughout the remainder of the study.

We then employ simulations to characterise how condensate properties depend on charge stoichiometry and chain length. Condensates are densest at charge neutrality, while excess charge of either sign lowers the phase separation tendency, with net negative charge having a more pronounced effect than a net positive charge of the same magnitude. We attribute this to the larger size of uridine relative to lysine, which lowers its charge density. This charge density difference also causes poly-U to show a modest, chain-length-dependent enrichment at the condensate interface relative to the bulk. The condensate components are conformationally more restricted at the interface than in the bulk. This conformational restriction increases with chain length and is more pronounced for poly-U than for poly-K. Potentials of mean force show that K–U attractions weaken while K–K and U–U repulsions strengthen with increasing chain length. Furthermore, small-world network analysis shows that shorter chains form more highly connected but more dynamic networks, whereas longer chains form less connected networks with longer-lived contacts.

## Methods

### Materials

Poly-L-lysine hydrobromide was purchased from Sigma-Aldrich (Lot 0000482613, 4–15 kDa by viscosity; 19–72 residues; monomer molecular weight: 209 g/mol) and used without further purification. Poly-U RNA oligomers (U15, U20, U25, U30, and U35) were purchased from Eurofins Genomics with standard desalted purification, resuspended in RNase-free water, and stored at -80 °C.

### Turbidity measurements

A 1:1 molar ratio of poly-L-lysine and poly-U RNA, calculated based on monomer concentrations, was used to investigate coacervate formation as a function of RNA length. Five poly-U oligonucleotides of different lengths (U15, U20, U25, U30, and U35) were tested. Poly-L-lysine was prepared at a final monomer concentration of 2 mM in 20 mM HEPES–NaOH (pH 7.0) containing 150 mM NaCl. Poly-U RNA was added immediately before measurement to a final monomer concentration of 2 mM, resulting in a 1:1 monomer ratio in a total reaction volume of 15 µL. Coacervate formation was assessed by measuring the turbidity of 2 µL of samples at 500 nm (OD_500_) using a NanoDrop OneC spectrophotometer (Thermo Fisher Scientific) with baseline correction at 750 nm. The first absorbance measurement was performed immediately after the addition of the poly-U RNA to the sample and gentle mixing by pipetting three to five times. Samples were then incubated at room temperature for 15 minutes before a second OD_500_ measurement was recorded. At least three independent biological replicates were performed for each poly-U length. Five biological replicates were analyzed for U15, U20, and U35, whereas three biological replicates were analyzed for U25 and U30. Each biological replicate was measured in technical triplicate. The corresponding combined standard deviations of the mean absorbance values were calculated using equation 1

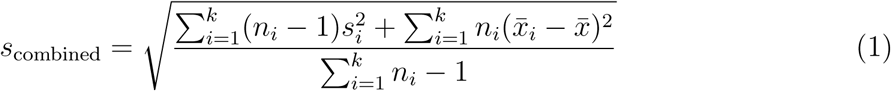

where *k* is the number of biological replicates, *n_i_* the number of technical replicates for biological replicate *i*, *x̄_i_* is the mean of the technical replicates, *s_i_*^2^ the variance of the technical replicates, and *x̄* is the overall mean of all biological replicates.

### Stoichiometry calculations

Poly-lysine, poly-uridine, and poly-glutamate (poly-E) chains with x residues per chain are abbreviated as Kx, Ux, and Ex, respectively. Stoichiometries are calculated from the number of monomers. For example, a K25/U30 system at a 1:2 peptide:RNA ratio and with a total of 200 chains contains 75 chains of K25 (1875 monomers) and 125 chains of U30 (3750 monomers). Details of the system compositions and stoichiometries are provided in Table S1.

### Phase coexistence simulations

Molecular dynamics (MD) simulations were performed at constant temperature and box volume (NVT ensemble) using the coarse-grained CALVADOS force fields.^25,38^ The force field parameters are provided in Table S2. Following standard CALVADOS protocols, all simulations used the Langevin integrator with an integration time step of 10 fs and a friction coefficient of 0.01 ps*^−^*^1^. Simulations were performed at 293.15 K and an ionic strength of 0.15 M (equivalent to 150 mM concentration of monovalent salt).

To minimize finite size effects, phase coexistence simulations were carried out using a slab geometry setup (Fig. 1). The simulation box was 12 nm x 12 nm in the *xy*-plane and 150 nm along the *z* direction (unless noted otherwise).

**Figure 1:**
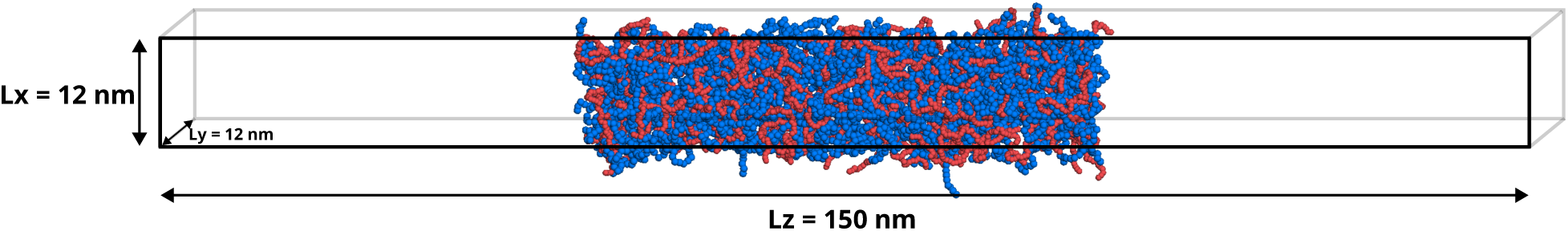
Snapshot from the slab simulation of K35–U35. K35 and U35 are shown in red and blue, respectively. The U35 nucleobases are not shown for clarity. The dimensions of the periodic simulation box are 12 nm x 12 nm x 150 nm.

Details of the system compositions are provided in Table S1. To accelerate phase separation, during the initial 10^7^ steps of the simulations, a bias potential was applied to pull each particle along the *z*-dimension towards the center of the box,^39^ *k*_pull_ |*z* − *z*_0_|, with *k*_pull_ = 0.02 kJ mol*^−^*^1^ nm*^−^*^1^. Subsequently, the systems were equilibrated for 2 × 10^6^ steps in the absence of the bias potential. Finally, production simulations were performed for 500 ns (5 × 10^7^ steps). Coordinates were saved every 10^4^ steps (0.1 ns), yielding 5000 frames per simulation. The final 1000 frames were used for analysis unless otherwise specified (see Fig. S1 for convergence). For each system, the simulations were repeated 8 times and all analyses were performed using 8 × 1000 frames.

### Condensate density

To determine the densities of the dense and dilute phases, the interface width, and interface positions, the double-tanh function

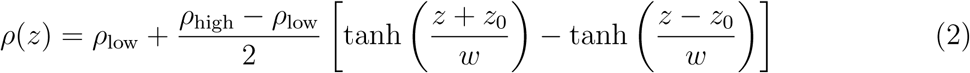

was fitted to the density profiles *ρ*(*z*) along the slab dimension (the *z*-axis in our setup), where *ρ*_low_ and *ρ*_high_ are the densities of the dilute and condensate phases, respectively, *z*_0_ is the interface position, and *w* is the interface width.

To obtain numerically robust results, the fitting procedure involved the following steps.

1. After normalization to the z-range [0, 1], the systems were translated to [−0.5, 0.5] with the slab centered at *z* = 0.
2. *ρ*(*z*) was scaled to a maximum of 1.0.
3. Equation (2) was fitted to these normalized density profiles.
4. Fit parameters were back-transformed to original (physical) coordinates and density scales.

### *R_g_*,*R_ee_*-based conformational entropy

The conformational entropies of the chains were estimated from the joint probability distributions of radius of gyration (*R_g_*) and end-to-end distance (*R_ee_*). The two collective variables used, *R_g_* and *R_ee_*, describe the global dimensions/extension of a chain but they do not include its full internal degrees of freedom. Therefore, the quantity computed below reflects only the entropy associated with the joint probability distribution of these two variables and should be understood as a low-dimensional proxy (and not as a complete measure) for the conformational entropy of the chain.

To resolve the *R_g_*,*R_ee_*-based conformational entropies of the chains as a function of their position in the condensate (slab), we proceeded as follows.

1. The slab dimension (*z*-axis) was uniformly divided into 100 bins.
2. Each chain was assigned to one of the 100 bins based on its center of geometry.
3. For each bin, (*R_g_, R_ee_*) pairs were collected from all chains assigned to that bin, across the last 1000 frames of each of the 8 independent simulation repeats (8000 frames total). These pairs were combined into a 2D histogram to estimate the joint probability density for that bin.
4. Grid limits for the kernel density estimator (KDE) were determined jointly over all (*R_g_, R_ee_*) pairs from all systems (K/U, both chain species, all chain lengths, and all isolated-chain references), to ensure a common grid for all entropy calculations.
5. A 2D Gaussian KDE was fitted to each bin’s pooled (*R_g_, R_ee_*) pairs using KDEpy (`FFTKDE`). Probability density values were estimated from the KDE on the common 200 × 200 grid.
6. Conformational entropy was computed via

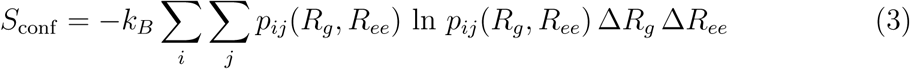 where *k_B_* is the Boltzmann constant, *p_ij_*(*R_g_, R_ee_*) is the probability density at grid cell (*i, j*), Δ*R_g_* and Δ*R_ee_* are the grid spacings.

*S*_conf_ is only defined up to an additive constant that depends on the units of *R_g_* and *R_ee_*. Since the same grid and units are used for all entropy calculations, this constant cancels out when computing differences Δ*S*. Therefore, we do not report absolute *S*_conf_ values but only ΔS.

### *R_g_*,*R_ee_*-based conformational entropy: bulk condensate vs. interface

The change in *R_g_*,*R_ee_*-based conformational entropy upon condensation was calculated as follows:

1. For each chain, the conformational entropy 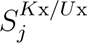 per bin *j* along the *z*-axis was calculated using the joint (*R_g_*, *R_ee_*) probability distribution as detailed in the previous section.
2. The conformational entropy of the isolated chain, 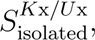, was calculated using the same method.
3. The change in conformational entropy upon condensation was calculated as:

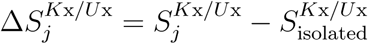
4. The net change in conformational entropy for the whole system was calculated as:

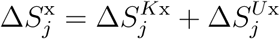
5. The interface positions (*z*_1_, *z*_2_) and interface width (*w*) were determined from the density profile along *z*.
6. Each bin was classified as interfacial or bulk:

- Interfacial: bin centre in [*z*_1_ − *w, z*_1_ + *w*) or (*z*_2_ − *w, z*_2_ + *w*]
- Bulk: bin centre in [*z*_1_ + *w, z*_2_ − *w*]
7. Δ*S*_bulk_ was calculated as the mean of Δ*S_j_* over bulk bins, and Δ*S*_interface_ as the mean of Δ*S_j_* over interfacial bins.

### Calculation of RDFs

RDFs were calculated for K–U pairs, and for inter-chain K–K and inter-chain U–U pairs, using the following protocol.

1. Reference particles were selected from the condensate bulk, defined as *z/L_z_* ∈ (0.45, 0.55), corresponding to (67.5, 82.5) nm for *L_z_* = 150 nm.
2. Because the box length along *x* and *y* is 12 nm, RDFs can only be resolved up to half this length; a cutoff of *r*_max_ = 5.5 nm was used accordingly.
3. Partner particles were selected within (67.5 − *r*_max_, 82.5 + *r*_max_) = (62, 88) nm along *z*. This wider selection window ensures that every reference particle has a complete, unbiased neighbourhood within *r*_max_, avoiding artefacts from an artificially truncated partner population.
4. RDFs (*g_ij_*(*r*)) were computed for each reference–partner pair *i, j* at distance *r* and averaged over frames and replicates.
5. The Potential of Mean Force (PMF) is *W_ij_*(*r*) = −*k_B_T* ln *g_ij_*(*r*), where *i* and *j* are K-U, interchain Ks and interchain Us.

### Small-world network coefficient

The small-world character of the inter-chain contact networks was quantified using the coefficient *σ*.^40^ The following protocol was used to calculate *σ*:

For every frame of a trajectory, each chain was represented as a node of a graph *G^′^*, with inter-chain contacts represented as edges.

1. Two chains, irrespective of identity, were considered to be in contact if their minimum distance of approach was ≤ 1.0 nm. This criterion was used to construct the full adjacency matrix *A^′^* and populate the edges of *G^′^*.
2. The largest connected component *G* was extracted from *G^′^*, with adjacency matrix *A*. Restricting the analysis to *G* is necessary because the mean shortest path length *L* (step 6) diverges for disconnected graphs. The giant component fraction, *f*_connected_, was calculated as

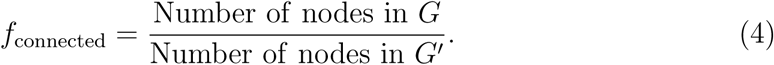
3. From *G*, the mean probability that two randomly chosen nodes are connected was calculated as

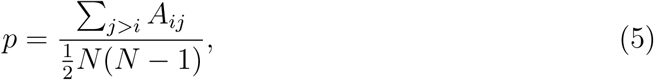 where *N* is the number of nodes in *G*.
4. The global clustering coefficient *C* was calculated as

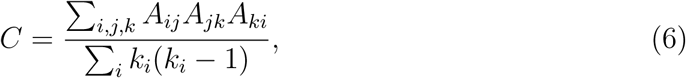 where *k_i_* = Σ_*j*_ *A_ij_* is the degree of node *i*.
5. The mean shortest path length *L* was calculated as the average geodesic distance between all pairs of nodes in 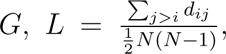 where *d_ij_* is the shortest-path distance (number of edges) between nodes *i* and *j*, obtained via breadth-first search (`networkx.average_shortest_path_length`).
6. 128 independent, connected, Erdős–Rényi random graphs,^41^ each with *N* nodes and the same connection probability *p* as calculated in step 4, were constructed. The ensemble-averaged global clustering coefficient, *C_r_*, and mean shortest path length, *L_r_*, were calculated for these random graphs.
7. The small-world coefficient *σ* was calculated as

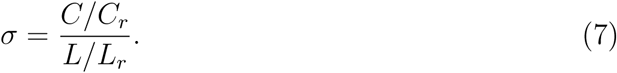
8. Steps 1–8 were performed for each of the final 1000 frames from each of the 8 replicates to yield the values reported here.

A network is classified as small-world if *C/C_r_* ≫ 1 while *L* ≈ *L_r_*. A network is classified as percolated if *f*_connected_ ≈ 1.

### Connectivity lifetimes

Contact (connectivity) lifetimes between chains (nodes) were characterised using the full adjacency matrix *A^′^*, following the protocol below.

1. For each pair (*i, j*) with *j > i*, the contact time series *c_ij_*(*t*) was extracted.
2. Pairs that were never in contact (∑*_t_ c_ij_*(*t*) = 0) or always in contact (zero variance) were excluded from the analysis.
3. For the remaining pairs, the deviation from the mean contact state was calculated as *δc_ij_*(*t*) = *c_ij_*(*t*) − ⟨*c_ij_*⟩, where ⟨*c_ij_*⟩ is the time-averaged value of *c_ij_*. The normalised autocorrelation function (ACF) for each pair was calculated as

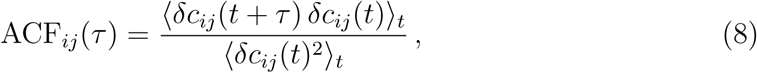 and averaged over all included pairs to give the ensemble ACF,

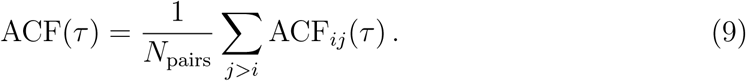

The resulting ACFs were further averaged over ACFs from replicate trajectories and fitted to *f* (*τ*) = exp(−*τ/τ_c_*) to obtain the connectivity lifetime *τ_c_*.

### List of Software

We have used only open-source software for this study. Snapshots were generated using PyMOL and VMD.^42^ Analyses were performed using Python, SciPy^43^ and MDAnalysis.^44,45^ Figures were prepared using Matplotlib,^46^ Jupyter and Inkscape.

## Results and Discussion

### RNA chain length modulates condensate properties

To provide an experimental basis for our computational study, we first used turbidity measurements to investigate the phase separation propensity of poly-K–poly-U mixtures as a function of RNA chain length. Based on previous work, we anticipated that longer oligonucleotides would stabilize condensates, at least for the short to intermediate chain length regime examined here.^4,21,47^ We prepared mixtures of commercially available poly-K with poly-U of defined length, denoted Ux, and systematically varied x from 10 to 35 in steps of 5 nucleotides (Ux with x = 10, 15, 20, 25, 30, 35, see *Methods* and Table S1). Turbidity was measured as the optical density at 500 nm (OD_500_) of mixtures at a 1:1 K:U monomer ratio and 2 mM monomer concentrations at 25 °C in 150 mM NaCl, HEPES–NaOH pH 7.0 (see *Methods*). As expected, OD_500_ increased with poly-U chain length (Fig. 2a), consistent with a greater propensity to form condensates.

**Figure 2:**
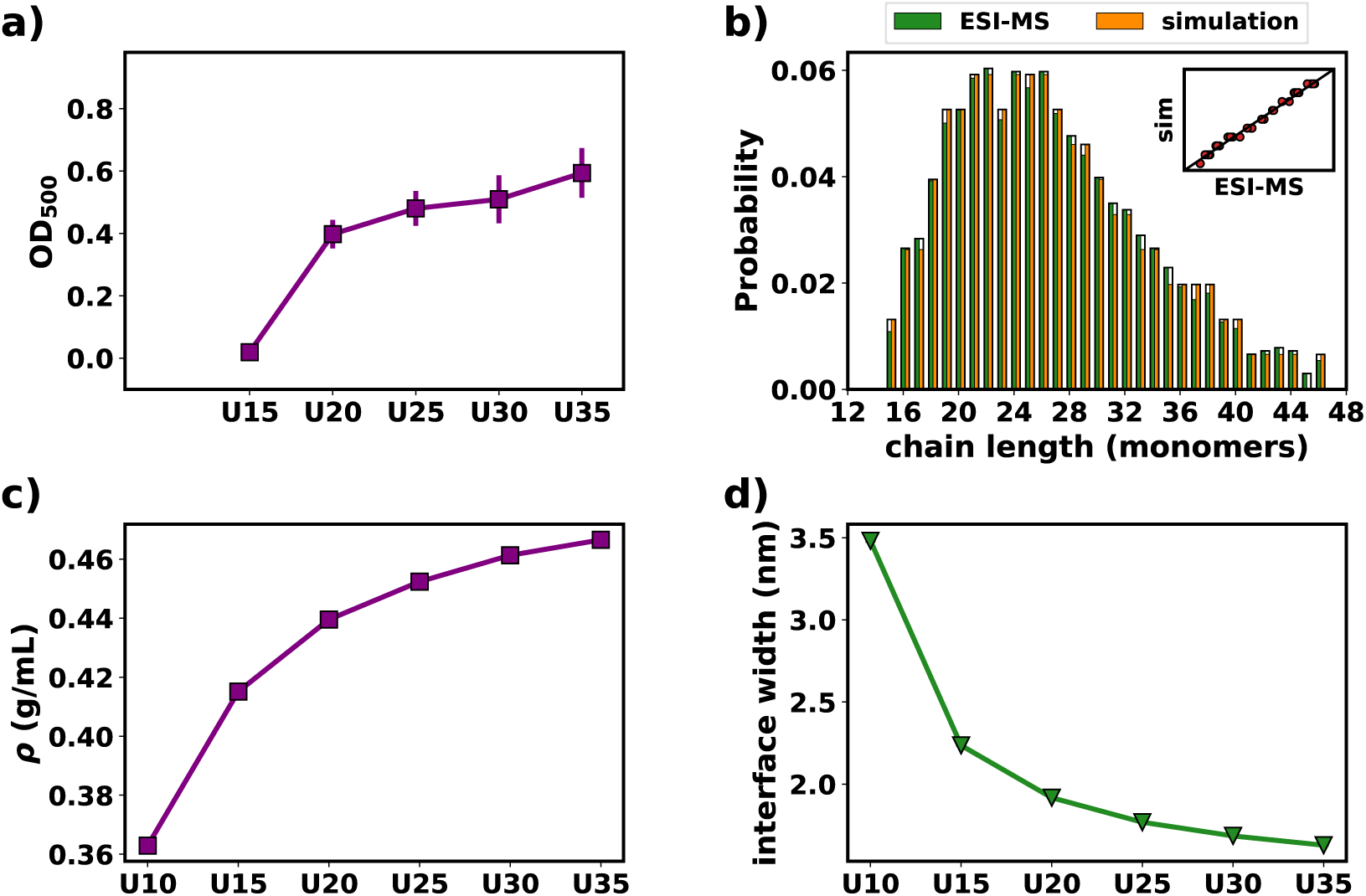
**a)** Turbidity versus poly-U chain length, measured experimentally via the optical density at 500 nm (OD_500_) at 15 min post incubation. **b)** Experimental poly-K chain length distribution determined by ESI-MS (in green), adapted from Le Vay et al. ^15^ compared to the poly-K chain length distribution used in our simulations (in orange). The plot in the inset compares the two distributions directly (the solid black line is the *y* = *x* line). **c)** Condensate density versus poly-U chain length from MD simulations. **d)** Interface width versus poly-U chain length from MD simulations.

To test whether this experimental trend is captured computationally, we performed phase coexistence MD simulations using the coarse-grained CALVADOS model (see *Methods*). The commercial poly-K used in our experiments is polydisperse, i.e., it comprises a distribution of chain lengths.^15^ A previous electrospray ionization mass spectrometry (ESI-MS) experiment^15^ revealed a broad distribution of chain lengths (Fig. 2b), with a mean value of 26.5 lysine residues. To mirror these conditions as closely as possible, we set up simulation systems containing a similar polydisperse ensemble of poly-K chains that reproduces the experimental distribution (compare green and orange histograms in Fig. 2b). This polydisperse poly-K was simulated together with monodisperse poly-U at 1:1 K:U monomer stoichiometry (that is, overall electroneutral simulation systems). The poly-U length was varied from 10 to 35 in steps of 5 nucleotides.

For each polydisperse poly-K/poly-U system, we determined the condensate densities and interface widths from the simulations (see *Methods*). Condensates become denser with increasing poly-U chain length (Fig. 2c), indicating stronger phase separation. Correspondingly, the interface width decreased (Fig. 2d), consistent with reduced fluctuations of the phase boundary and an increased interfacial tension.

We note that although the simulations predict stable phase separation for all systems examined, including U10 and U15, the turbidity assays do not show an increase in OD_500_ for these two compositions. One possible explanation for this apparent discrepancy might be that CALVADOS overestimates the phase-separation propensity of poly-K with the short U10/U15 oligonucleotides. Alternatively, it is also conceivable that U10 and U15 may form condensate-like assemblies experimentally, but turbidity is not increased because the droplets are too small and scatter too weakly to be detected. Scattering intensity increases steeply with particle size, and a low droplet volume fraction or refractive index contrast would further suppress OD_500_. Very slow coarsening kinetics could also keep droplets below the detection threshold, although we addressed this point here by performing two measurements after 0 and 15 minutes and did not find an indication of such slow kinetics. Further investigations would be warranted to discriminate between these scenarios, for example with additional microscopy experiments, which are beyond the scope of the present study.

### Polydisperse and monodisperse peptides show similar phase behavior

Computational modeling of polydisperse mixtures requires knowledge of the polymer length distribution. However, as this distribution is often not precisely known, simulations typically use polymers of the same length. To investigate the effect of this simplification, we compared two simulation setups, monodisperse K26 (chosen to match the mean peptide length determined by ESI-MS, see above) and the polydisperse poly-K mixture that matches the experimental distribution (Fig. 2b). For each of the two setups, phase coexistence simulations were carried out at 1:1 monomer stoichiometry with poly-U (Ux) of varying length (x = 10, 15, 20, 25, 30, 35; see *Methods* and Table S1).

The properties of monodisperse K26 and polydisperse poly-K are virtually identical across the range of poly-U lengths investigated (Fig. 3; see Fig. S2 for the density profiles along the slab). This quantitative correspondence between the mono- and polydisperse poly-K validates the use of the simpler simulation setup with a single peptide chain length. This simplification also allows finer control of poly-K chain lengths in this study. For the remainder of our study, we thus use monodisperse poly-lysine in the MD simulations, which we subsequently refer to as poly-K.

**Figure 3:**
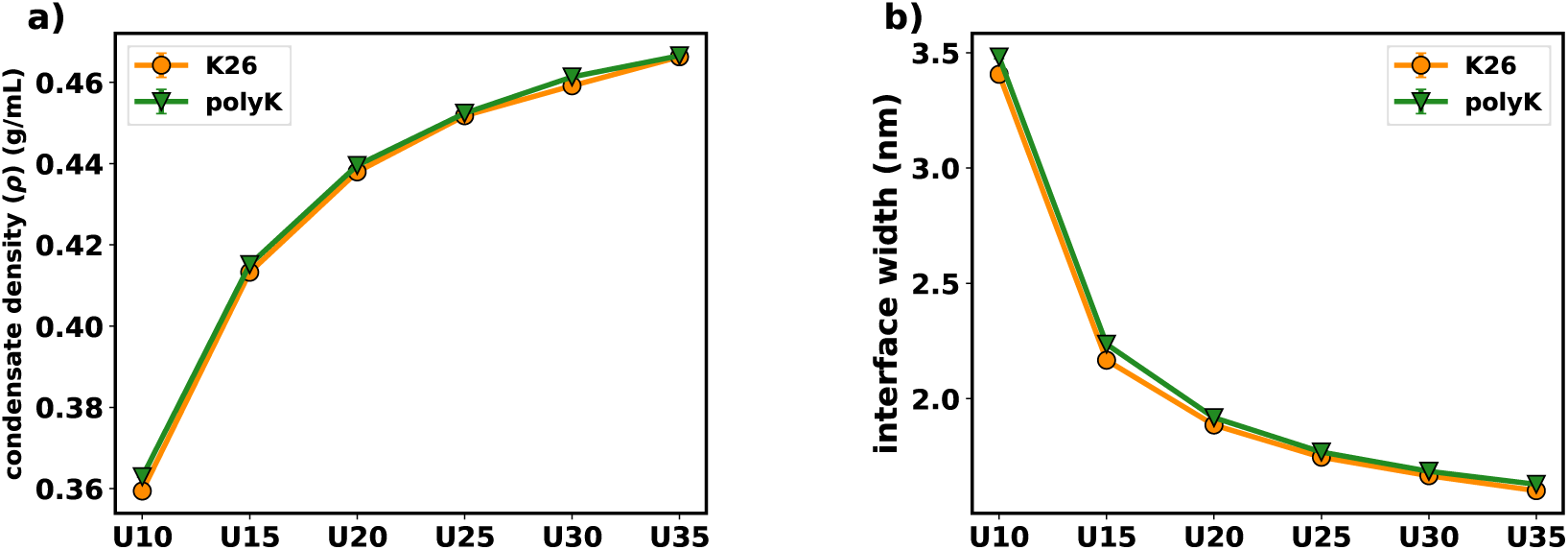
**a)** Condensate density vs poly-U chain length. **b)** Interface width vs poly-U chain length. The orange and green curves show the data from the simulations of the mono- and polydisperse peptides, respectively.

### Peptide:RNA stoichiometry modulates condensate properties

Next, we examined how charge excess affects condensate properties, using the K25/U25 system as an example. Phase coexistence simulations of the K25/U25 systems were performed across a range of K:U monomer ratios ranging from 2:1 (high net positive charge), 1.75:1, 1.5:1, 1.25:1, 1:1 (electroneutral), 1:1.25, 1:1.5, 1:1.75, to 1:2 (high net negative charge), see *Methods* for stoichiometry calculations and Table S1 for system compositions.

Fig. 4 shows that the charge balance critically determines phase separation propensity. Systems with a high net charge per monomer (+0.333, -0.273, and -0.333) do not phase-separate (Fig. 4a). For the phase-separated systems, the density of the condensate, *ρ*_high_, increases and the interface narrows as the system approaches charge neutrality (Figs. 4b and c). Notably, the condensates dissolve at a smaller charge magnitude on the negative side than on the positive side, revealing an asymmetry between the positive and negative charges in the system. Two negative ratios (net charge/monomer = −0.273, −0.333) fail to phase-separate, compared to only one positive ratio (+0.333). Furthermore, excess positive charge leads to the formation of denser condensates and narrower interfaces than the corresponding negative counterparts (Figs. 4b and c). This asymmetry suggests that the sign of the excess charge, not merely its magnitude, affects phase separation propensity of poly-K–poly-U mixtures. We hypothesise that this arises from a difference in charge density, defined as charge per unit volume of the monomer. Lysine and uridine carry the same magnitude of charge, but lysine’s smaller volume gives it a higher charge density, that is, the charge is more localised.

**Figure 4:**
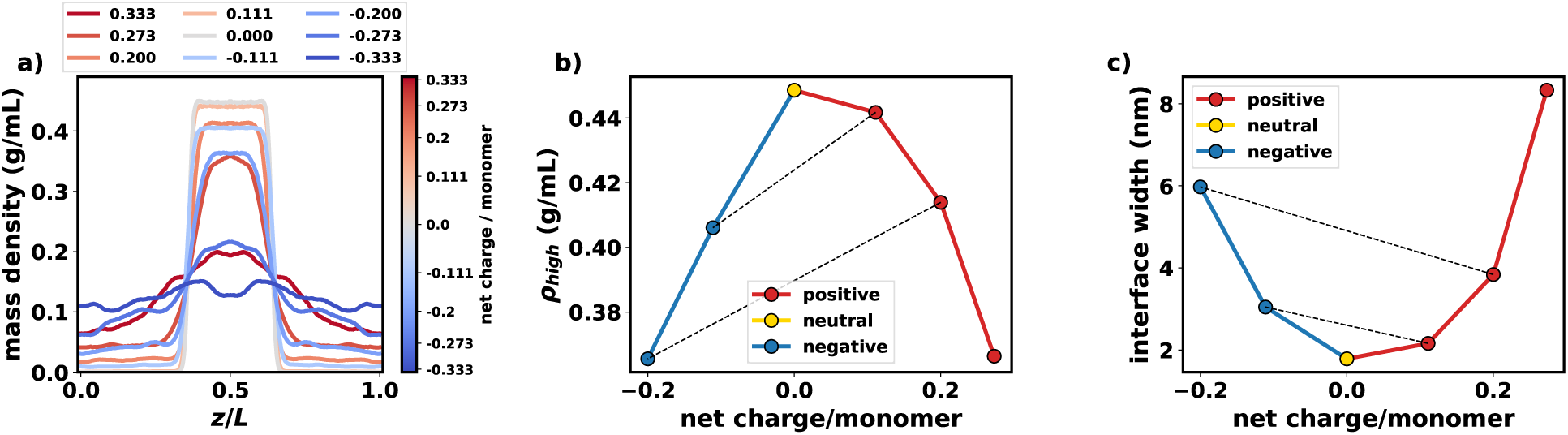
**a)** Density profiles of K25–U25 condensates along the slab dimension for systems with different net charges. **b)** Condensate density vs. net charge per monomer. **c)** Interface width vs. net charge per monomer. Dashed black lines in b) and c) connect systems with the same magnitude of excess charge.

### Charge density asymmetry drives RNA enrichment at the interface

Next, we turned to the internal structure of the condensates formed in the simulations, with a focus on the charge distribution. The charge density profiles of Kx–Ux condensates, for x = 35 (Fig. 5) and x = 10, 15, 20, 25, 30 (Fig. S3), show that all systems except x = 10 form stable condensates. K10/U10 does not phase separate, which we attribute to the shorter chains providing fewer favourable inter-chain contacts. For x = 15–35, the RNA is slightly enriched at the interface relative to the peptide component (poly-K), which is correspondingly depleted there and enriched in the bulk. We quantify the percentage interfacial enrichment using the following formula:

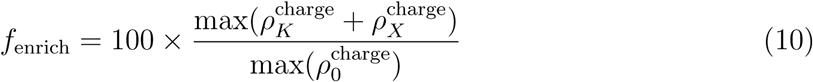

**Figure 5:**
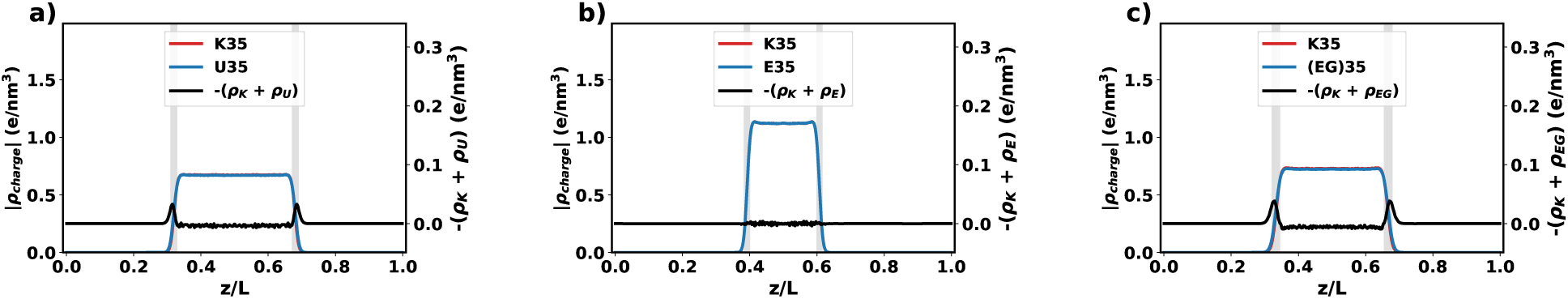
Charge density along *z* for the three condensate systems: a) K35/U35, b) K35/E35, and c) K35/(EG)35. In each panel, K35 is shown in red, the second component in blue, and the total charge density in black.

where 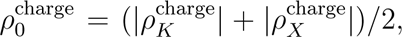, and *X* is the negatively charged monomer, that is, U or E. Fig. S3 indicates that *f*_enrich_ increases with chain length. The data shown in Fig. S4 support this trend, showing that K35 – U35 exhibits the strongest poly-U interface enrichment. However, even for K35 – U35 the effect is still modest, with an enrichment of 4.8%.

In contrast to K35 – U35, simulations of K35 – E35 did not show interfacial enrichment (Fig. 5b). Compared to U, the monomeric unit E (glutamate) has a single-bead topology in the CG model and thus a higher charge density, similar to K. To determine how monomer topology and charge density govern interfacial enrichment, we simulated K35 – (EG)35, where the two-bead (EG) unit has a lower charge density than E. K35/(EG)35 shows interfacial enrichment (Fig. 5c), with *f*_enrich_ = 5.4%. Since (EG) does not share U’s topology, yet shows a similar enrichment effect, we conclude that monomer topology does not critically determine enrichment at the interface. We further conclude that charge density asymmetry between the component monomers is a primary driver of interfacial enrichment, consistent with the absence of enrichment in K35/E35. Charge density is known to be an important factor driving protein/peptide–RNA condensation.^19,20,27^ Our simulations indicate that differences in the charge densities of protein/peptide and RNA monomers can introduce subtle nuances in condensate structure.

### Conformational entropies at the interface vs. bulk

The previous section showed that poly-U is slightly enriched at the interface relative to the bulk of the condensate. We next compared the *R_g_, R_ee_*-based conformational entropies of the polymers (see *Methods*) between these two regions to determine whether interface and bulk differentially restrict chain conformations. For each component, we first calculated the conformational entropy of an isolated chain in solution, as a reference. We then calculated the conformational entropies of the chains within the condensate, resolved along the slab dimension (*z*-axis). The change in conformational entropy upon condensation is 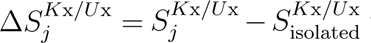 where *j* is the bin along *z* (see *Methods*). Fig. S5 shows the conformational entropies along the *z*-axis for all chain lengths. We then separated the bulk and interfacial contributions, denoted by Δ*S*_bulk_ and Δ*S*_interface_ respectively, using the interface positions and widths determined in Figs. 5 and S3 (see *Methods*).

The plots in Figs. 6a, b, c show the change in entropy for the bulk and for the interface vs. chain length (x) for poly-K (Δ*S_K_*_x_), poly-U (Δ*S_U_*_x_), and both components together (Δ*S_K_*_x_ + Δ*S_U_*_x_), respectively. The changes in conformational entropy at the interface and in the bulk show non-monotonic behaviour across chain lengths. Interestingly, poly-K chains of length 20 and above exhibit a net positive change in conformational entropy upon condensation (Fig. 6a), indicating that the poly-K chains access a broader conformational ensemble inside the condensate than an isolated chain in dilute solution. This is counterintuitive, since the condensate provides a crowded, confined environment, which is expected to restrict the accessible conformational space. Screening of charges by nearby poly-U reduces intra-chain electrostatic repulsion, allowing the chains to access more collapsed conformations in the condensate than in isolation, as shown in Fig. S6. While the crowded environment reduces mean *R_g_* relative to corresponding isolated chains across all chain lengths in the condensate (Fig. S6), it does not simply compress the conformational ensembles. The *R_g_* distributions broaden relative to the isolated chain, indicating a wider range of accessible conformations. This result is in line with the net conformational entropy gain (Fig. 6), where the loss of extended conformations is outweighed by the gain in accessible collapsed states for poly-K chains of length 20 and above.

**Figure 6:**
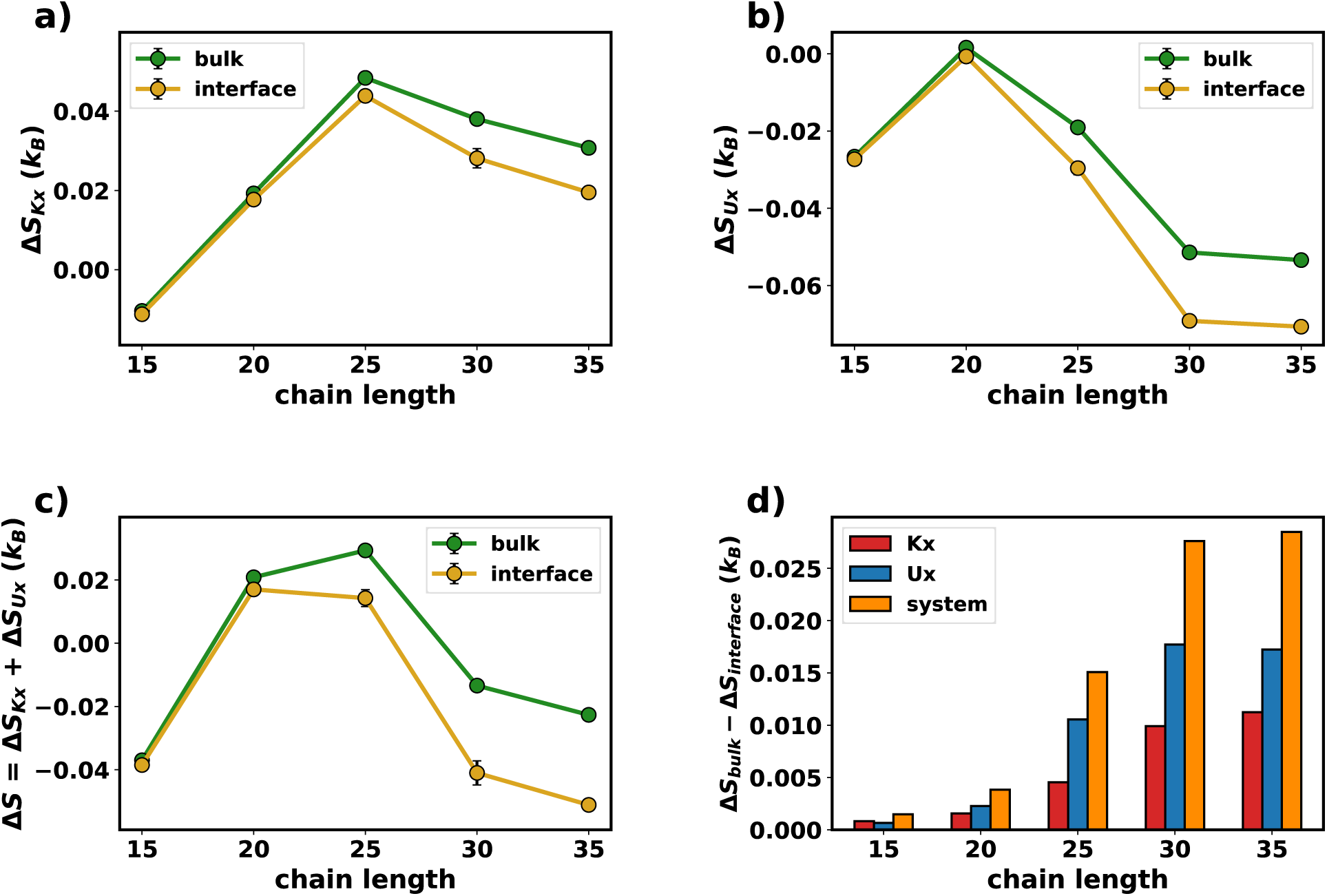
Net change in conformational entropy vs. chain length, bulk (green) vs. interface (yellow) for: **a)** Poly-K, Δ*S_K_*_x_. **b)** Poly-U, Δ*S_U_*_x_. **c)** Total system, Δ*S* = Δ*S_K_*_x_ + Δ*S_U_*_x_. **d)** Interface−bulk difference in Δ*S* vs. chain length, for poly-K (red), poly-U (blue) and the total system (orange).

Notably, the change in conformational entropy in the bulk of the condensate is never smaller than that at the interface, regardless of chain length. The bulk and interface curves nearly coincide for x=15 and 20, indicating comparable entropy changes in both regions, whereas for x=25, 30, and 35 the bulk values lie increasingly above the interface, reflecting a growing disparity between the two with increasing chain length (Fig. 6a–c). This trend is summarised in Fig. 6d, which shows the difference Δ*S*_bulk_ −Δ*S*_interface_ growing monotonically with chain length for Kx, Ux, and the combined system. Therefore, conformational ensembles are more restricted at the condensate interface than in the bulk, with the difference being larger for poly-U than for poly-K and increasing with chain length.

The coarse-grained force field used here (CALVADOS) is an implicit-solvent model with one bead per amino acid and two beads per nucleotide, whose parameters were optimized to reproduce experimental single-chain observables at a given temperature and ionic strength. Its pairwise interactions are not pure mechanical potential energies but effective free energies that implicitly incorporate the entropy related to the degrees of freedom integrated out during coarse-graining. Consequently, the conformational entropies (or entropy differences) reported here describe only the contributions of the retained, coarse-grained degrees of freedom under this effective potential, and will differ from the values of the corresponding atomistic, explicitly solvated chains. Furthermore, any entropy contribution from the eliminated degrees of freedom that varies with local environment (e.g., between the dilute and dense phases) is not resolved explicitly and is implicitly assumed to be transferable across the conditions probed. We therefore interpret the reported entropy differences only qualitatively, as an internally consistent, comparative measure that helps to rationalise the conformational behavior generated by the CG model, rather than as a quantitative estimate of the true thermodynamics.

Taken together, the above analyses show that the interface of poly-K – poly-U condensates is slightly enriched in RNA (Figs. 5, S3) and imposes greater conformational restriction on RNA (Fig. 6). For systems containing both structured and unstructured RNA along with poly-K, such as those explored by Le Vay et al.,^15,16^ this entropy penalty should affect the two RNA species differently. Structured RNA, such as a ribozyme, is already conformationally preorganised and restricted by its fold, and it thus has little entropy left to lose upon localising at the interface. Unstructured RNA, such as a ribozyme’s substrate, is expected to pay a substantially higher entropy penalty. Thus, we hypothesise that structured RNA should preferentially localise at the interface compared to its unstructured substrate. Condensation of ribozymes with poly-K and their substrates is known to enhance ribozyme activity. ^15,16^ Preferential interfacial enrichment of the ribozyme could provide an additional mechanistic contribution to this enhancement. Condensation with poly-K already enhances activity by increasing the local concentration of ribozyme and substrate, and interfacial enrichment of the ribozyme would add to this through a separate mechanism. Testing this hypothesis in multicomponent condensates is a possible direction for future work.

### Chain length modulates effective interactions among monomers

Having characterised the differences in density and conformational entropy between the condensate interface and bulk in the previous section, we now turn to the condensate bulk. To that end, we calculated radial distribution functions (RDFs) between K–U, interchain K–K, and interchain U–U pairs (see *Methods* for details).

The RDFs for K–U, interchain K–K and interchain U–U are plotted in Fig. S7. The potential of mean force (PMF), *W* (*r*) = −*k_B_T* ln *g*(*r*), where *g*(*r*) is the RDF, is shown in Fig. 7a for the K–U interactions; the PMFs for the interchain K–K and U–U pairs are shown in Fig. S8. Fig. 7a shows that K–U has an attractive effective potential beyond volume exclusion effects. The inset in Fig. 7a focuses on how the PMF minima vary with chain length. The positions of the minima remain at 1.18 nm, but the well depth decreases as chain length increases. Fig. 7b shows the well depth as a function of chain length (x). The well-depth approaches its maximum asymptotically with increasing chain length. We fitted the well-depth values to *f* (x) = *A*(*B* − *e^−C^*^x^). The inset in Fig. 7b compares the well depths predicted from the fit with those obtained from simulations, confirming the accuracy of the exponential model. K–U interactions become less attractive with increasing chain length, possibly due to increased shielding from the higher local density of U monomers at longer chain lengths. Increased effective repulsion between interchain lysine and interchain uridine further supports this interpretation. Fig. S8 shows that interchain repulsion between K–K and U–U strengthens with increasing chain length, possibly because local enrichment of like-charged monomers becomes more pronounced in longer chains.

**Figure 7:**
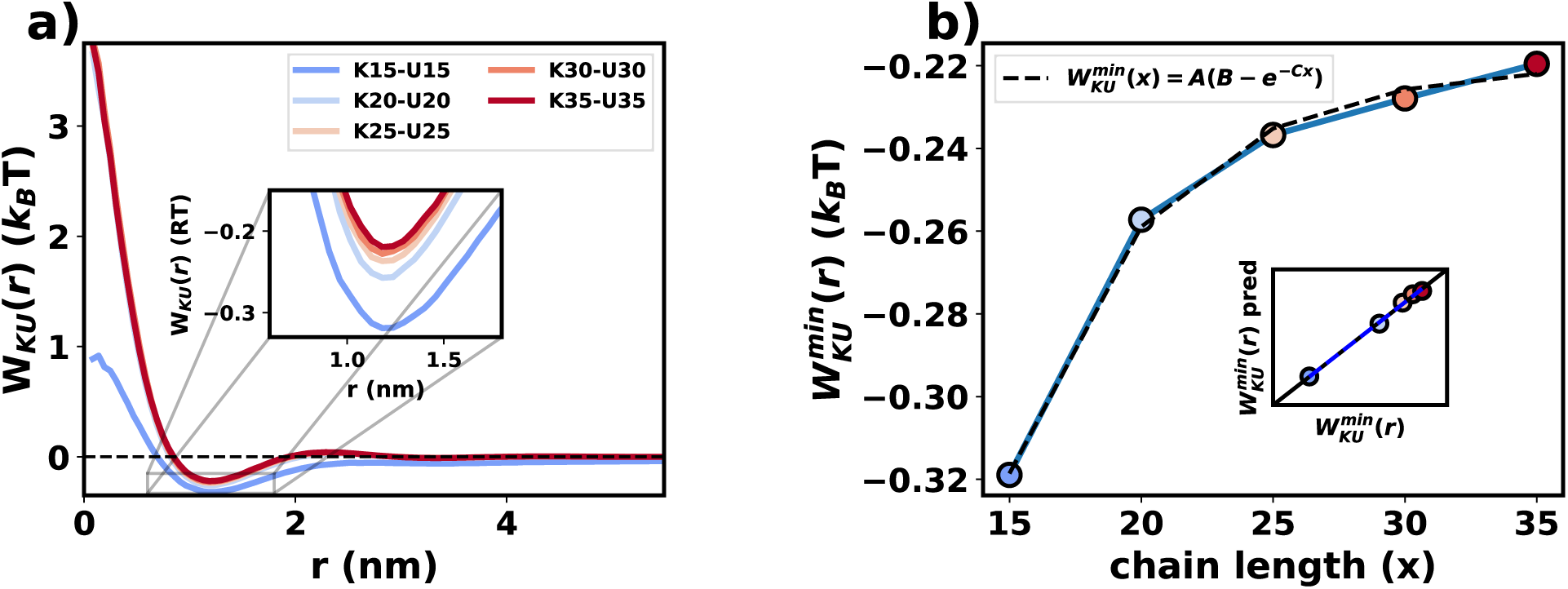
**a)** Potentials of mean force (PMF) for K–U pairs. **b)** PMF well depth vs. chain length. The dashed black line denotes the exponential fit. The inset shows the correlation between actual and predicted values.

### Condensates form small-world networks

To further probe the internal structure of the condensates, we examined inter-chain connections and their dynamics using adjacency matrices (*A*) and small-world network analysis.^40,48^ First, each chain was represented as a node in a graph, irrespective of its molecular identity. For each frame in each replicate, the adjacency matrix was calculated using a distance-based cutoff: two chains are labeled as connected if their minimum inter-chain distance is ≤ 1.0 nm. The minimum inter-chain distance is defined as the smallest distance among all inter-chain beads, for a given pair of chains. Since all Kx/Ux simulations with matched chain lengths contain 300 chains, this yields a 300×300 adjacency matrix for each frame, replicate, and chain length. The clustering coefficient ratio (*C/C_r_*) and the mean shortest path length ratio (*L/L_r_*) were calculated for every frame and replicate, as described in *Methods*. The small-world coefficient was then calculated as 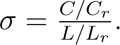 The time- and replicate-averaged *σ* is shown in Fig. 8a.

**Figure 8:**
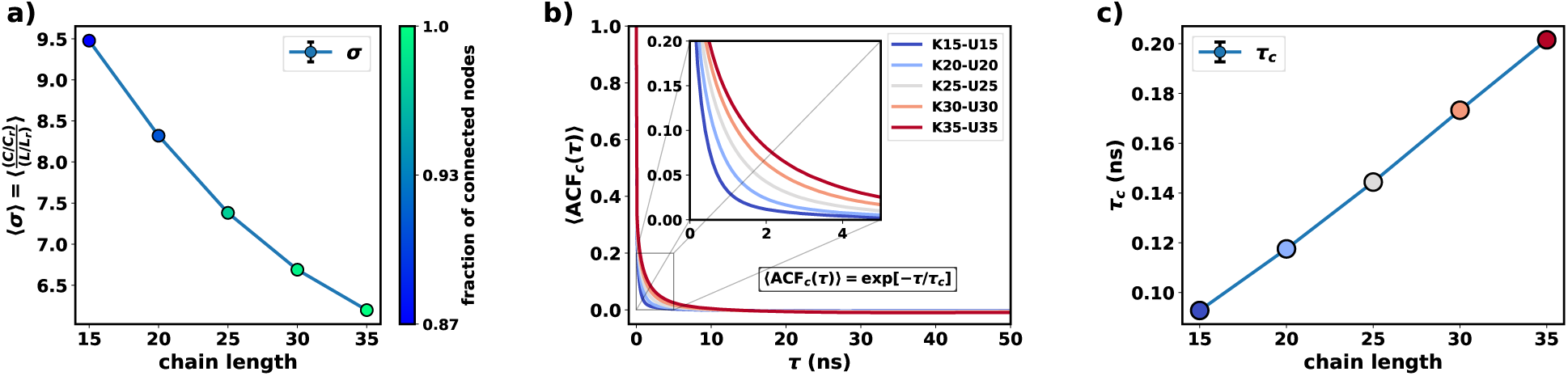
**a)** Small-world coefficient (*σ*) vs. chain length. **b)** Contact autocorrelation functions (ACF) for inter-chain connectivity, across chain lengths (x = 15, 20, 25, 30, 35). **c)** Characteristic contact decay times (*τ_c_*) vs. chain length.

Fig. 8a shows that condensates form small-world networks across the simulated chain lengths (x = 15 to 35), with the small-world coefficient decreasing monotonically with chain length. Shorter chains exhibit higher clustering coefficients (from 16.3 for x=15 to 11.3 for x=35), while the *L/L_r_* ratio remains comparatively low and stable (1.71 to 1.82) across all chain lengths (Fig. S9). This indicates that as chain length increases, condensates retain small-world character but with progressively weaker clustering. Despite this trend, the condensates achieve system-spanning network connectivity, with the fraction of chains belonging to a single, giant network ranging from 87% (x=15) to 100% (x=35) across the simulated chain lengths (Fig. 8a). The condensates therefore form small-world, system-spanning percolation networks.

To characterise the dynamics of inter-chain connectivity and its dependence on chain length, we calculated the time series of contact formation for all inter-chain pairs. Chains that never formed a contact (minimum distance of approach always *>* 1.0 nm) or were always in contact were excluded from analysis as their contact autocorrelation function is undefined. For the rest of the pairs, we computed the contact autocorrelation function (ACF), as described in *Methods*, and averaged across all connected pairs within each replicate. The pair-averaged ACF is denoted by ACF*_c_*(*τ*). Individual replicate ACFs are shown in Fig. S10. The replicate-averaged ACF, ⟨ACF*_c_*(*τ*)⟩, is plotted against time lag *τ* for each chain length in Fig. 8b. Connectivity lifetimes increase with chain length, indicating that longer polymers maintain inter-chain contacts over longer timescales.

To quantify the chain-length dependence of connectivity lifetimes, the ensemble-averaged ACFs were fitted with an exponential decay, ⟨ACF*_c_*(*τ*)⟩ = *e^−τ/τ_c_^*. The extracted decay time constants *τ_c_* and their (negligibly small) fitting uncertainties are shown in Fig. 8c. For K15–U15, *τ_c_* ≤ 0.1 ns, which is below the 0.1 ns time resolution of the trajectories. The overall trend is that the connectivity lifetimes increase nearly linearly with chain length, indicating progressively longer lived interchain contacts in longer polymers. However, the sub-nanosecond contact lifetimes indicate that all poly-K–poly-U condensates investigated are highly dynamic and liquid-like.

These results show that percolation is robust across all chain lengths, with 87–100% of chains belonging to a single, giant network. Chain-neighborhood interconnectivity, in contrast, decreases monotonically with chain length, as reflected in the declining clustering ratio *C/C_r_* (16.3 for K15 to 11.3 for K35), which drives the corresponding decline in the small-world coefficient *σ* (9.5 for K15 to 6.2 for K35). This trend is consistent with the behaviour of the potential of mean force (Fig. 7). Compared to shorter chains, longer chains show a shallower K–U well depth and higher interchain K–K and U–U repulsion, disfavouring tight local clustering.

Interestingly, contact dynamics follow the opposite trend, with connectivity lifetimes increasing with chain length (Fig. 8b,c). This might be attributed to the number of available contact points between two chains rather than contact strength. Longer chains present more potential points of contact, allowing two nearby chains to remain connected over longer timescales by shifting between different contact points. Shorter chains, with fewer such points, are more likely to lose contact once their limited points of engagement break.

## Conclusions

Our work demonstrates that CALVADOS-3 combined with CALVADOS-RNA reproduces phase separation of poly-lysine – poly-uridine binary mixtures, validated against experimental turbidity measurements. Both simulations and experiments show that longer poly-U chains promote condensate formation with poly-K. Furthermore, the simulations show that, within the CALVADOS framework, monodisperse K26 reproduces the phase behaviour of polydisperse poly-K, justifying the use of simplified simulations with monodisperse poly-K. Positively charged condensates, with a net charge of up to 0.33 per monomer, are denser and have sharper interfaces than their negatively charged counterparts of equal charge magnitude. In charge-neutral condensates, RNA is modestly enriched at the interface (by up to approximately 5%), while poly-K is slightly enriched in the condensate bulk. Using the 35-mer polymers (K35/U35) as an example, we simulated K35 – E35 and K35 – (EG)35 as controls. K35 – E35 does not show interface enrichment while K35 – (EG)35 shows similar enrichment of the negatively charged (EG)35 component at the interface (also by approximately 5%). Thus, the coarse-grained simulations suggest that charge density per monomer plays a dominant role in interfacial enrichment, whereas the molecular topology is less important.

Our results have to be interpreted carefully, given the approximations of the CG model. For example, the two-beads-per-nucleotide mapping used in the CALVADOS force field^25^ might contribute to the pronounced charge density difference between the lysine and uridine monomers, and hence enhance interface enrichment. Other CG force fields, such as HPS^24,34,49^ and Mpipi,^50^ adopt a one-bead-per-nucleotide monomer mapping, similar to peptides, and it might be worthwhile to systematically compare the different CG force fields in future work.

In lieu of direct experimental evidence, it remains an open question whether the interfacial enrichment observed in the simulations is a genuine physical effect or a simulation artifact. For the moment, the phenomenon remains a computational prediction, and conclusive experimental evidence is needed to establish whether it occurs in reality. Because the predicted interfacial region is only a few nanometres wide and the enrichment is of the order of 5%, it lies far below the resolution of optical, including super-resolution, fluorescence microscopy. Ensemble methods that are sensitive to interfacial charge or composition are therefore more promising. Since RNA enrichment renders the outer layer of the condensate negatively charged, it should be reflected in the electrokinetic properties of the droplets. Single-condensate zeta-potential measurements have been established for peptide–poly-U condensates.^51^ If the electrophoretic mobility is measured as a function of the peptide:RNA ratio, our simulations predict that the point of zero mobility is shifted towards excess poly-K for pairs with mismatched monomer charge densities, such as poly-K – poly-U, but not for a matched pair such as poly-K – poly-E. Surface-specific nonlinear optical methods such as second-harmonic generation, which have recently been used to probe the surface potentials of condensates,^52^ could provide complementary information. Furthermore, the interfacial excess of a component is related to the dependence of the interfacial tension on its chemical potential via the Gibbs adsorption equation. Measuring the ultralow interfacial tension of the coacervates^53^ for small excesses of either component could thus provide an indirect thermodynamic test. Finally, the composition profile across the interface could in principle be resolved directly by X-ray or neutron reflectometry at a macroscopic, planar coacervate–supernatant interface, using contrast variation to highlight the RNA component, as recently demonstrated in solution scattering of RNA–peptide condensates.^54^

Having established the interfacial enrichment of RNA, we characterised the change in conformational entropy for poly-K and poly-U in condensates relative to their respective isolated chains, separating this change into interfacial and bulk contributions. We found that the interface imposes a greater conformational restriction than the bulk, and this disparity grows monotonically with chain length, more markedly for poly-U than for poly-K. This suggests that the interfacial entropy penalty should differentially affect structured and unstructured RNA. A folded RNA, such as a ribozyme, is conformationally preorganised and has little conformational entropy left to lose at the interface, whereas an unstructured substrate strand pays a higher entropic cost to localise there. Structured RNA may therefore preferentially accumulate at the condensate interface, offering an additional mechanistic contribution, alongside local concentration effects, to the enhancement of ribozyme activity observed in poly-K – RNA condensates.^15^

Poly-U was chosen here as a model RNA owing to its high flexibility and low propensity for base stacking and secondary structure. It is therefore worth considering to what extent our findings transfer to other homopolynucleotides and to heterogeneous or structured RNA. Within the CALVADOS model, all nucleobases share the same stickiness parameter and differ only in their bead size and mass (Table S2). Base stacking, base-specific hydrogen bonding and base pairing are not represented, and thus the only base-specific difference the model can resolve is the monomer volume. As the adenine and cytosine beads are larger than uracil, the charge-density mechanism proposed above would predict interfacial enrichment of poly-A and poly-C at least as pronounced as for poly-U, and comparable behaviour for poly-G. Within the model, we therefore expect this effect to be generic for peptide–RNA pairs with mismatched monomer charge densities.

Real nucleobases differ considerably in stacking propensity, hydrophobicity and hydrogen bonding. Even in poly-K – nucleotide coacervates, the non-electrostatic contribution to coacervation decreases in the order G, A, U, C, in line with nucleobase stacking free energies.^55^ Protein-free RNA phase separation is likewise modulated by nucleobase identity.^56^ Condensates of poly-A with arginine-rich peptides are more salt-resistant and less dynamic than the corresponding poly-U and poly-C condensates.^54^ Homopolymeric RNAs give rise to condensates with distinct material properties,^29^ and G-quadruplex formation can modulate the properties of RNA–peptide condensates.^12^ With respect to the interfacial enrichment and conformational entropy reported here, we speculate that base stacking and hydrogen bonding might have two opposing consequences. On the one hand, they strengthen RNA–RNA contacts. Since a chain at the interface has fewer neighbours than in the bulk, this additional cohesion favours the bulk and is therefore expected to counteract the electrostatically driven interfacial enrichment of RNA. On the other hand, conformationally pre-organised chains such as stacked single strands (e.g., poly-A) and folded RNAs (e.g., G-quadruplexes) have less conformational entropy to lose at the interface, which by itself would favour their interfacial enrichment. This is consistent with our hypothesis that structured RNAs, such as ribozymes, should preferentially localise at the condensate interface. The net effect for a given RNA depends on the balance between these two contributions and the charge-density mismatch, and cannot be resolved with the present coarse-grained model. Resolving these effects will require additional experiments and coarse-grained simulations with nucleotide-specific interaction parameters.

To gain more detailed insight into how interactions among the components are governed by chain length, we calculated their potentials of mean force (PMFs). As expected, K–U interactions are attractive and all K–K and U–U interchain interactions are repulsive. With increasing chain length, the K–U attraction decreases while interchain K–K and U–U repulsion increases. These trends possibly stem from increased local charge density at longer chain lengths. This results in enhanced electrostatic shielding between oppositely charged monomers and increased repulsion between like-charged ones.

Finally, for a deeper look into condensate structure, we show that condensates form small-world, percolating networks across all chain lengths. Characterising the network connectivity lifetimes via contact autocorrelation functions, we find that shorter chains form networks with more local contacts and higher clustering, consistent with their more favourable K–U pairwise interactions, but with contacts that are exchanged rapidly. Longer chains form less clustered, less connected networks but sustain individual inter-chain contacts over longer timescales owing to the greater number of alternative contact points between chains that are already in contact. Therefore chain length governs not only the topology of the interaction network but also the kinetics of contact formation and dissociation within the condensate.

With regard to prebiotic scenarios, in which functional oligomers were likely short, we note that both simulations and turbidity measurements suggest an apparent lower chain-length limit for phase separation in the binary poly-K/poly-U system under the conditions studied here: K10/U10 does not phase-separate in the simulations, whereas U10 does phase-separate with longer poly-K (Fig. 2c). This indicates that the relevant quantity is the combined multivalency of both partners rather than the length of the RNA alone. This apparent limit should not be interpreted as a fundamental lower bound for prebiotic peptide–RNA coacervation. In the mean-field picture of complex coacervation, there is no sharp minimum chain length. Instead, decreasing chain length reduces the driving force for complexation, shrinking the two-phase region and lowering the critical salt concentration.^47^ Short oligomers can therefore phase-separate at lower ionic strength or higher concentration. For example, K10 forms coacervates with ATP and ADP at low ionic strength, although these coacervates dissolve at about 100 mM KCl, below the salt concentration used here.^57^ Environmental concentration mechanisms such as wet–dry cycling could further shift these requirements. Moreover, poly-K/poly-U is close to a purely electrostatic limiting case. Additional interactions, such as cation–*π* interactions of arginine, nucleobase stacking or Mg^2+^ bridging, are expected to lower the minimum chain length further.

Finally, functional RNAs and peptides need not drive phase separation themselves; they can partition into condensates formed by other, longer species, as shown for ribozymes and their substrates in poly-K/RNA condensates.^15,16^ The minimum chain length required for binary coacervation therefore does not necessarily impose a lower size limit on functional RNAs that could have benefited from prebiotic compartmentalisation.

Taken together, from a broader perspective, our results show how small differences in the molecular interactions can affect the microstructure of biomolecular condensates. These insights may open ways to tune the properties of biocondensates in a targeted manner by manipulating the molecular interactions.

## Acknowledgments

This work was supported by the Deutsche Forschungsgemeinschaft (DFG) under Germany’s Excellence Strategy – EXC 2033 – 390677874 – RESOLV. A.W. acknowledges support from the Alexander von Humboldt Foundation through a fellowship for postdoctoral researchers.

## Author Declarations

### Author Contributions

L.V.S. and H.M. conceptualized the project and provided supervision. C.N. and J.P. performed and analysed the experiments. A.W. developed simulation methodology, performed simulations and formal analysis, created visualizations. A.W. and L.V.S. drafted the manuscript. All authors contributed to manuscript revision.

### AI Disclosure

During manuscript preparation and revision, Claude was used for language editing, literature search, and drafting of text passages, which were checked and revised by the authors

## Data Availability

Simulation data used for analysis and figure preparation are available at https://doi.org/10.17877/RESOLV-2026-MTK94KC6. Analysis codes can be made available upon request.

## Supplementary Information Summary

**SI Files:** *S1*. CALVADOS force field parameters; *S2*. Experimental optical density measurements for phase separation assays at 0 min of incubation; *S3*. Experimental optical density measurements for phase separation assays at 15 min of incubation; *S4*. Commercial polyK lengths adapted from Le Vay et al. ^15^

**SI Tables:** *S1*. Details of simulation systems (chain lengths, box dimensions, residue counts, charge per monomer); *S2*. CALVADOS force field parameters (masses, *λ*, *σ*, *ɛ*, charges for amino acids and RNA nucleotides).

**SI Figures:** *S1*. Convergence assessment of K35/U35 simulations via density profiles, dilute-phase density, dense-phase density, interface width, and condensate width over the final 200 ns; *S2*. Charge density profiles comparing polydisperse (poly-K) and monodisperse (K26) peptide systems paired with Ux (x = 10–35); *S3*. Charge density profiles for Kx–Ux systems with matched chain lengths (x = 10–30); K10–U10 does not phase-separate; *S4*. Interfacial enrichment percentage (*f*_enrich_) vs. chain length; *S5*. Change in conformational entropy per bin along the slab coordinate *z*, for poly-K, poly-U, and the combined system (x = 15–35); *S6*. Comparison of *R_g_* distributions between poly-K in the condensate and in isolation (x = 15–35); *S7*. Radial distribution functions (K–U, inter-chain K–K, inter-chain U–U pairs); *S8*. Potential of mean force (PMF) for inter-chain K–K and U–U pairs; *S9*. Small-world clustering coefficient ratio (*C/Cr*) and mean shortest path length ratio (*L/Lr*) vs. chain length; *S10*. Node connectivity autocorrelation functions (ACFs) across replicates, for all chain lengths.

