## supplementary_information for "Chain Length Dependence of poly-Lysine – poly-Uridine Condensate Structure and Properties"

E-mail: abdul.wasim@ruhr-uni-bochum.de; lars.schaefer@ruhr-uni-bochum.de

### Supplementary Tables

**Table S1: Details of the simulation systems.**

| name | x | y | # Kx chains | # Ey/Uy chains | q* | # residues | $L_z$** |
|---|---|---|---|---|---|---|---|
| polyK/U10 | – | 10 | 152 | 402 | 0.0 | 8038 | 150 |
| polyK/U15 | – | 15 | 152 | 268 | 0.0 | 8038 | 150 |
| polyK/U20 | – | 20 | 152 | 201 | 0.0 | 8038 | 150 |
| polyK/U25 | – | 25 | 152 | 161 | -0.001 | 8043 | 150 |
| polyK/U30 | – | 30 | 152 | 134 | 0.0 | 8038 | 150 |
| polyK/U35 | – | 35 | 152 | 115 | -0.001 | 8043 | 150 |
| K26/U10 | 26 | 10 | 150 | 390 | 0.0 | 7800 | 150 |
| K26/U15 | 26 | 15 | 150 | 260 | 0.0 | 7800 | 150 |
| K26/U20 | 26 | 20 | 150 | 195 | 0.0 | 7800 | 150 |
| K26/U25 | 26 | 25 | 150 | 156 | 0.0 | 7800 | 150 |
| K26/U30 | 26 | 30 | 150 | 130 | 0.0 | 7800 | 150 |
| K26/U35 | 26 | 35 | 150 | 111 | 0.002 | 7785 | 150 |
| K25/U25 (2:1) | 25 | 25 | 200 | 100 | 0.333 | 7500 | 150 |
| K25/U25 (1.75:1) | 25 | 25 | 190 | 109 | 0.273 | 7475 | 150 |
| K25/U25 (1.5:1) | 25 | 25 | 180 | 120 | 0.200 | 7500 | 150 |
| K25/U25 (1.25:1) | 25 | 25 | 166 | 133 | 0.111 | 7475 | 150 |
| K25/U25 (1:1) | 25 | 25 | 150 | 150 | 0.000 | 7500 | 150 |
| K25/U25 (1:1.25) | 25 | 25 | 133 | 166 | -0.111 | 7475 | 150 |
| K25/U25 (1:1.5) | 25 | 25 | 120 | 180 | -0.200 | 7500 | 150 |
| K25/U25 (1:1.75) | 25 | 25 | 109 | 190 | -0.273 | 7475 | 150 |
| K25/U25 (1:2) | 25 | 25 | 100 | 200 | -0.333 | 7500 | 150 |
| K10/U10 | 10 | 10 | 150 | 150 | 0.0 | 3000 | 150 |
| K15/U15 | 15 | 15 | 150 | 150 | 0.0 | 4500 | 150 |
| K20/U20 | 20 | 20 | 150 | 150 | 0.0 | 6000 | 150 |
| K25/U25 | 25 | 25 | 150 | 150 | 0.0 | 7500 | 150 |
| K30/U30 | 30 | 30 | 150 | 150 | 0.0 | 9000 | 150 |
| K35/U35 | 35 | 35 | 150 | 150 | 0.0 | 10500 | 150 |
| K35/E35 | 35 | 35 | 150 | 150 | 0.0 | 10500 | 150 |
| K35/(EG)35 | 35 | 35 | 150 | 150 | 0.0 | 15750 | 150 |

* q is the net charge per monomer = $\frac{\text{net charge}}{\text{total number of residues}}$

### denotes : number of

**$L_z$ is the box dimension along the z-axis in nm. The box dimensions along the x and y directions are $L_x$ and $L_y$ respectively. $L_x = L_y = 12$ nm.

**Table S2: CALVADOS force field parameters for protein amino acids and RNA nucleotides. Masses in Da, $\lambda$ is unitless, $\sigma$ in nm, $\varepsilon$ in kJ/mol, charge in elementary units. Amino acids are listed first, followed by RNA backbone and nucleotides.**

| Code | Name | mass | $\lambda$ | $\sigma$ | $\varepsilon$ | $q$ |
|---|---|---|---|---|---|---|
| R | ARG | 156.19 | 0.7408 | 0.6560 | 0.8368 | +1.0 |
| D | ASP | 115.09 | 0.0926 | 0.5580 | 0.8368 | -1.0 |
| N | ASN | 114.10 | 0.3707 | 0.5680 | 0.8368 | 0.0 |
| E | GLU | 129.11 | 0.0003 | 0.5920 | 0.8368 | -1.0 |
| K | LYS | 128.17 | 0.1381 | 0.6360 | 0.8368 | +1.0 |
| H | HIS | 137.14 | 0.4087 | 0.6080 | 0.8368 | 0.0 |
| Q | GLN | 128.13 | 0.3143 | 0.6020 | 0.8368 | 0.0 |
| S | SER | 87.08 | 0.4473 | 0.5180 | 0.8368 | 0.0 |
| C | CYS | 103.14 | 0.5923 | 0.5480 | 0.8368 | 0.0 |
| G | GLY | 57.05 | 0.7538 | 0.4500 | 0.8368 | 0.0 |
| T | THR | 101.11 | 0.2672 | 0.5620 | 0.8368 | 0.0 |
| A | ALA | 71.07 | 0.3377 | 0.5040 | 0.8368 | 0.0 |
| M | MET | 131.20 | 0.5171 | 0.6180 | 0.8368 | 0.0 |
| Y | TYR | 163.18 | 0.9506 | 0.6460 | 0.8368 | 0.0 |
| V | VAL | 99.13 | 0.2936 | 0.5860 | 0.8368 | 0.0 |
| W | TRP | 186.22 | 1.0335 | 0.6780 | 0.8368 | 0.0 |
| L | LEU | 113.16 | 0.5549 | 0.6180 | 0.8368 | 0.0 |
| I | ILE | 113.16 | 0.5130 | 0.6180 | 0.8368 | 0.0 |
| P | PRO | 97.12 | 0.3470 | 0.5560 | 0.8368 | 0.0 |
| F | PHE | 147.18 | 0.8906 | 0.6360 | 0.8368 | 0.0 |
| p | Phosphate | 194.10 | 0.0000 | 0.6954 | 0.8368 | -1.0 |
| r | Generic RNA | 126.30 | 1.1800 | 0.6238 | 0.8368 | 0.0 |
| a | Adenine | 134.10 | 1.1800 | 0.6430 | 0.8368 | 0.0 |
| u | Uracil | 111.10 | 1.1800 | 0.5958 | 0.8368 | 0.0 |
| g | Guanine | 110.00 | 1.1800 | 0.6033 | 0.8368 | 0.0 |
| c | Cytosine | 150.10 | 1.1800 | 0.6531 | 0.8368 | 0.0 |

### Convergence of the simulations

To assess convergence of the properties extracted from the simulations, the density profiles were computed for each trajectory frame over the last 2000 frames (200 ns) of the K35/U35 simulations. The per-frame profiles fluctuate around the time-averaged profile (bold black line in Fig. S1a). For quantitative analysis, we fitted the linear density from each frame using a double-tanh fit to extract the dilute-phase density ($\rho_{\text{low}}$), dense-phase density ($\rho_{\text{high}}$), interface position ($z_0$), and condensate width ($w$). These are plotted as functions of simulation time in Figs. S1b–e. All properties fluctuate around their mean values with no drift, confirming that the simulation times are sufficiently long for the condensates to equilibrate and the phase properties to converge. For all subsequent analyses, the last 1000 frames (400-500 ns) from each of the 8 replicates have been used.

### Supplementary Figures

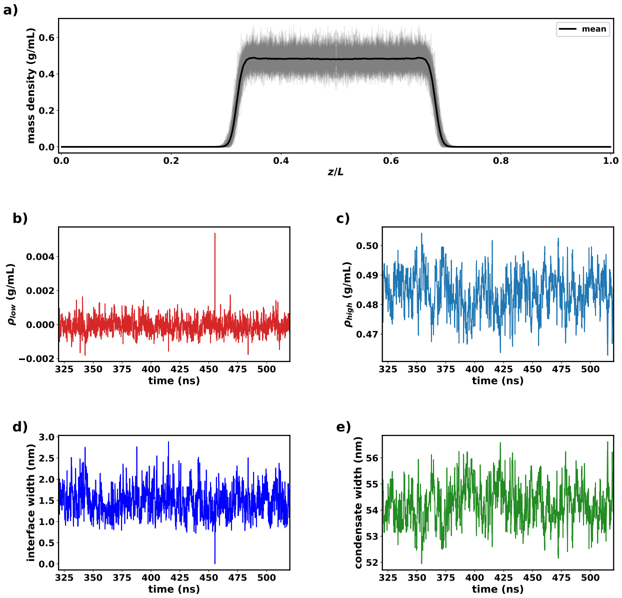


Figure S1: **a)** The time-averaged density profile of the condensate is shown as solid black line. The profiles from each single trajectory frame are shown in grey. **b)** Dilute phase density ($\rho_{low}$) vs simulation time. **c)** Dense phase (condensate) density ($\rho_{high}$) vs time. **d)** Condensate interface width vs time. **e)** Width of the condensate (slab) vs time.

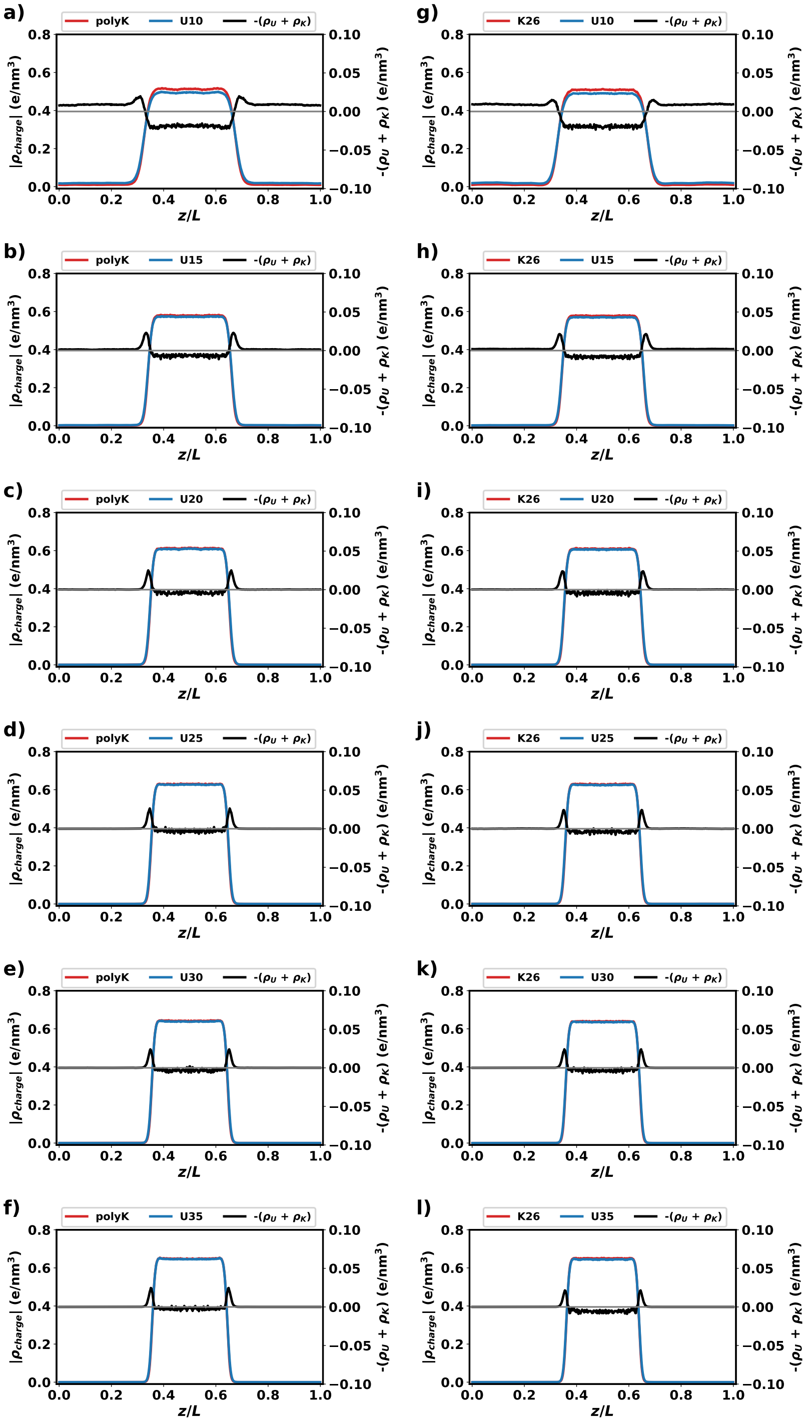


Figure S2: Charge density profiles. Red, blue, and black curves denote poly-K density, poly-U density, and the sum of the signed charge densities, respectively. The plots in the left column show the data for the polydisperse peptides, whereas the plots in the right column show the corresponding systems with monodisperse poly-K. **a)** polyK–U10, **b)** polyK–U15, **c)** polyK–U20, **d)** polyK–U25, **e)** polyK–U30, **f)** polyK–U35, **g)** K26–U10, **h)** K26–U15, **i)** K26–U20, **j)** K26–U25, **k)** K26–U30, and **l)** K26–U35.

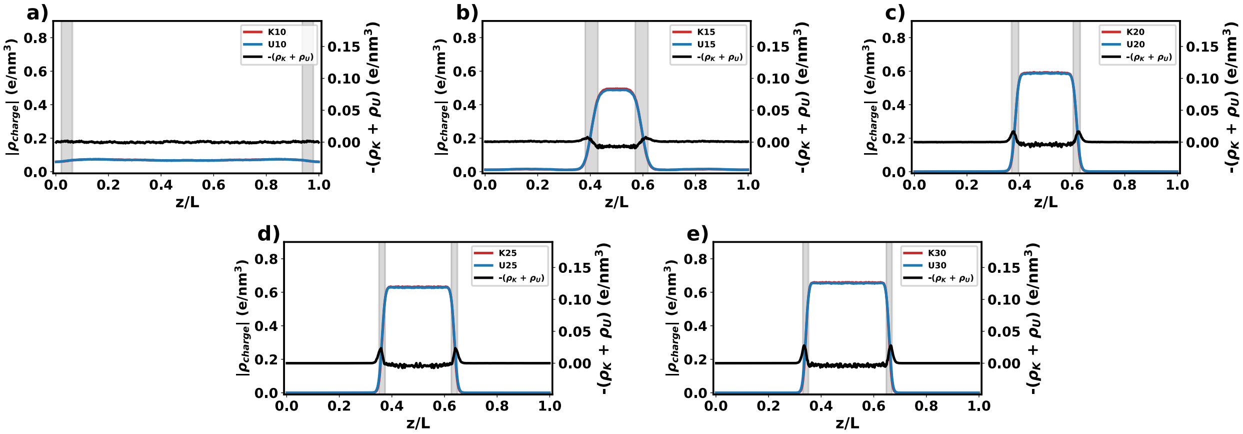



Figure S3: Charge density profiles. Red, blue, and black curves denote lysine density, uridine density, and the sum of the signed charge densities, respectively. **a)** K10–U10, **b)** K15–U15, **c)** K20–U20, **d)** K25–U25, and **e)** K30–U30. K10–U10 does not form condensates in the simulations.

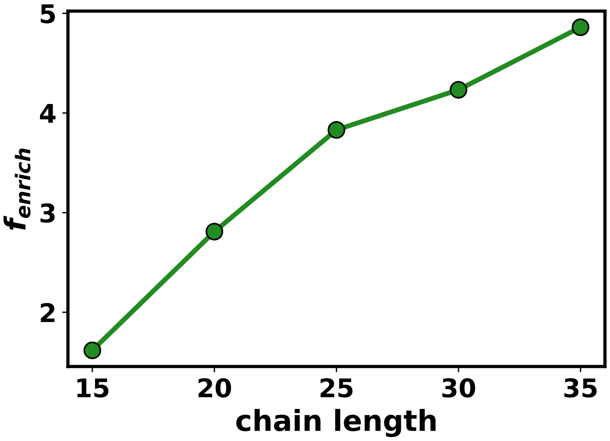



Figure S4: Enrichment percentage ($f_{\text{enrich}}$) vs. chain length.

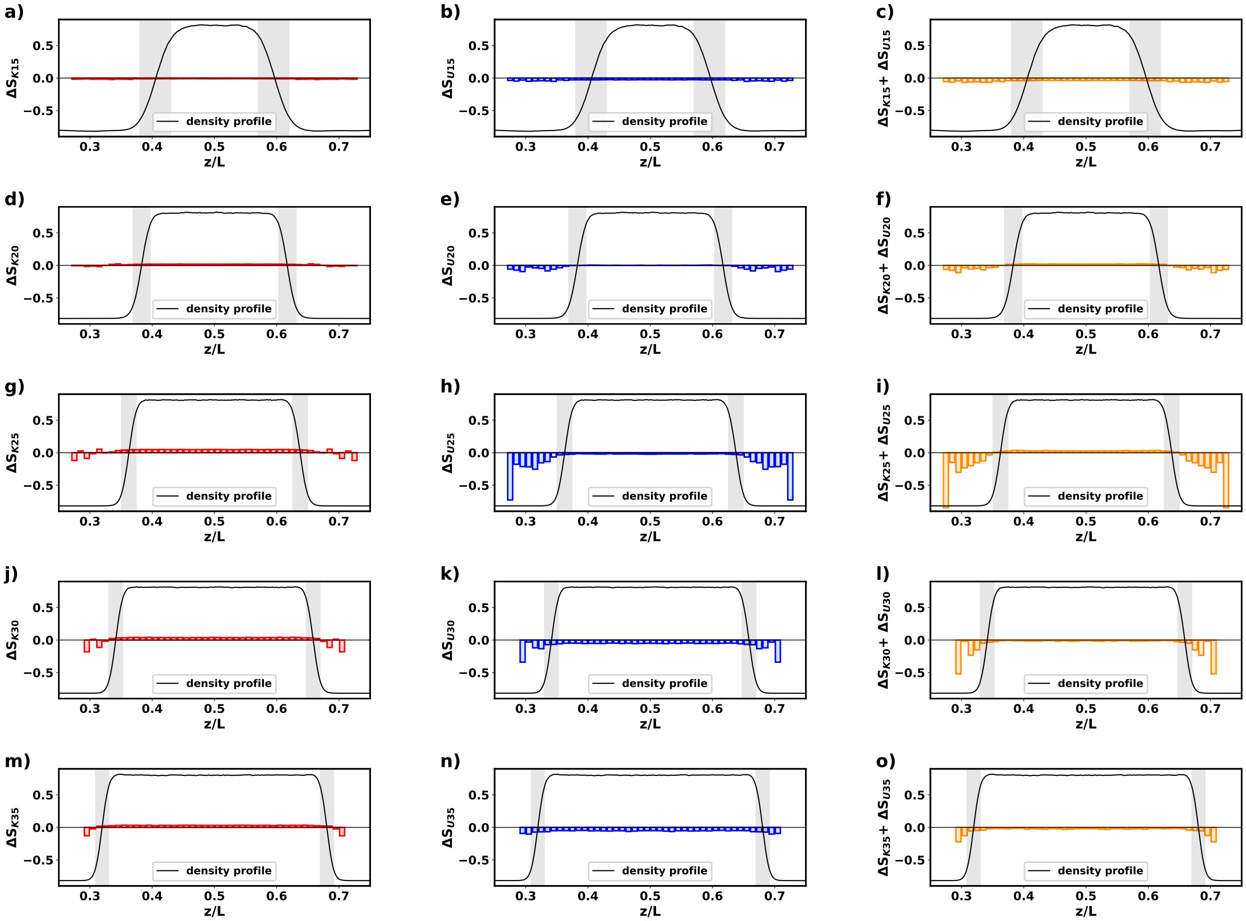


Figure S5: Conformational entropy difference per bin, plotted along $z$ for: **a)** K15 in K15–U15, **b)** U15 in K15–U15, **c)** K15–U15, **d)** K20 in K20–U20, **e)** U20 in K20–U20, **f)** K20–U20, **g)** K25 in K25–U25, **h)** U25 in K25–U25, **i)** K25–U25, **j)** K30 in K30–U30, **k)** U30 in K30–U30, **l)** K30–U30, **m)** K35 in K35–U35, **n)** U35 in K35–U35, and **o)** K35–U35. The black line denotes the density profile of the condensate along z; the grey regions indicate the interfaces.

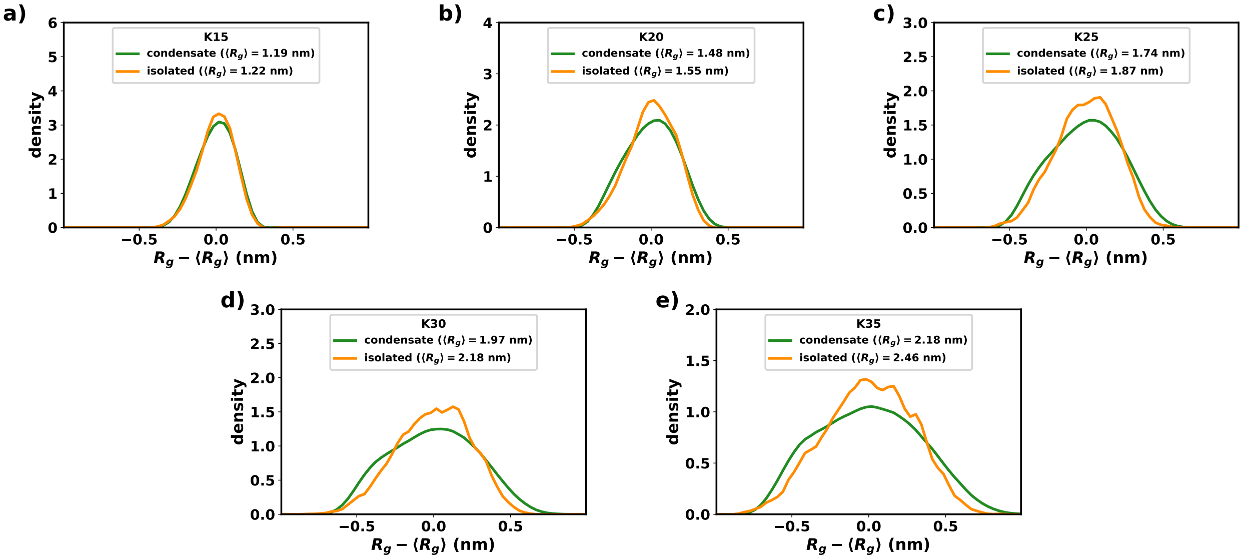


Figure S6: Comparison of $R_g$ distributions of poly-K in condensate (green) and a single (isolated) chain in solution (orange) for chain length: **a)** 15, **b)** 20, **c)** 25, **d)** 30, and **e)** 35.

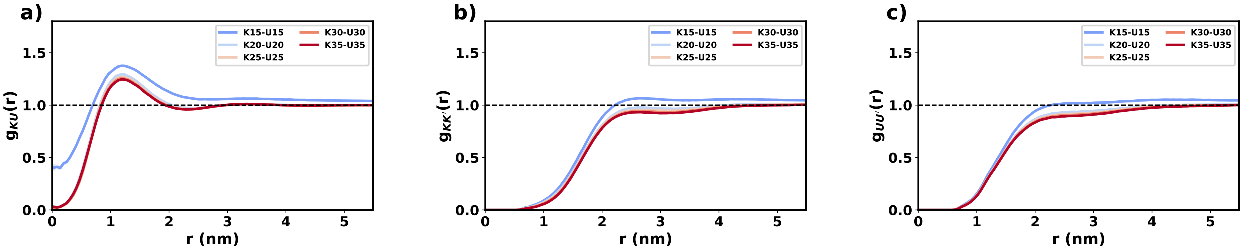


Figure S7: The radial distribution functions have been plotted against distance for **a)** K-U pairs. **b)** interchain K-K pairs. **c)** interchain U-U pairs. The dashed black line indicates $g(r) = 1$.

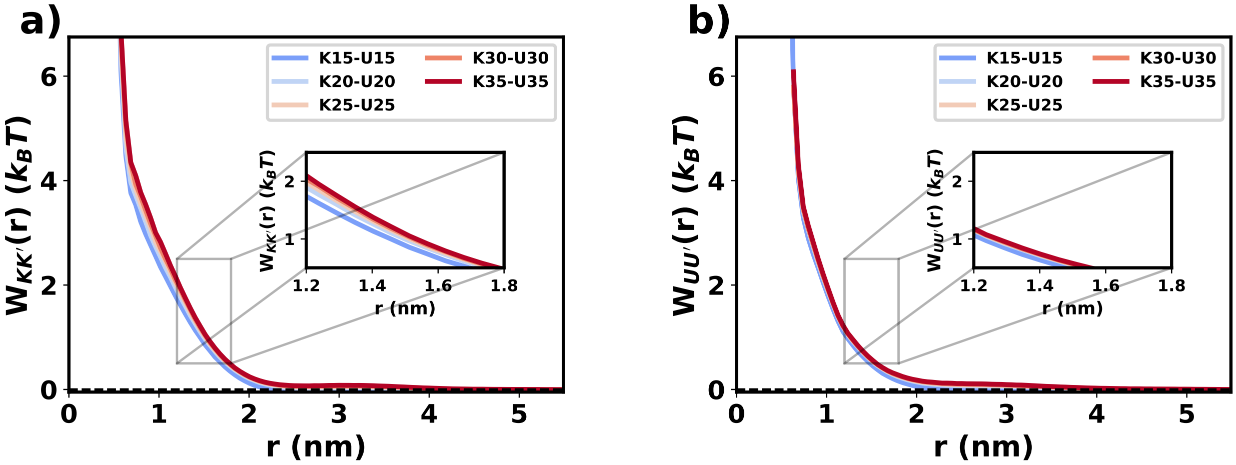


Figure S8: PMFs for **a)** interchain K-K pairs, and **b)** interchain U-U pairs.

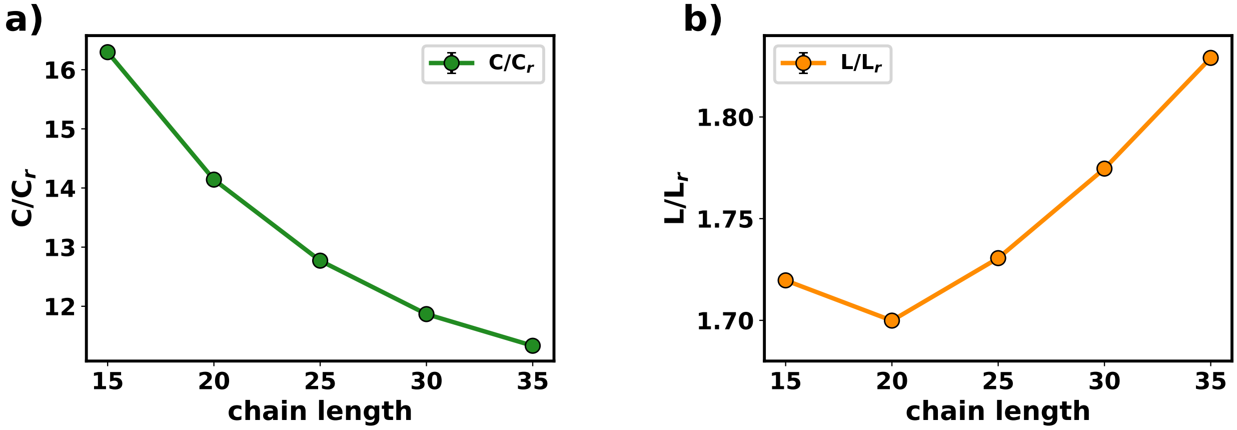


Figure S9: **a)** Clustering coefficient ratio ($C/C_r$) vs. chain length. **b)** Mean shortest path length ($L/L_r$) vs. chain length.

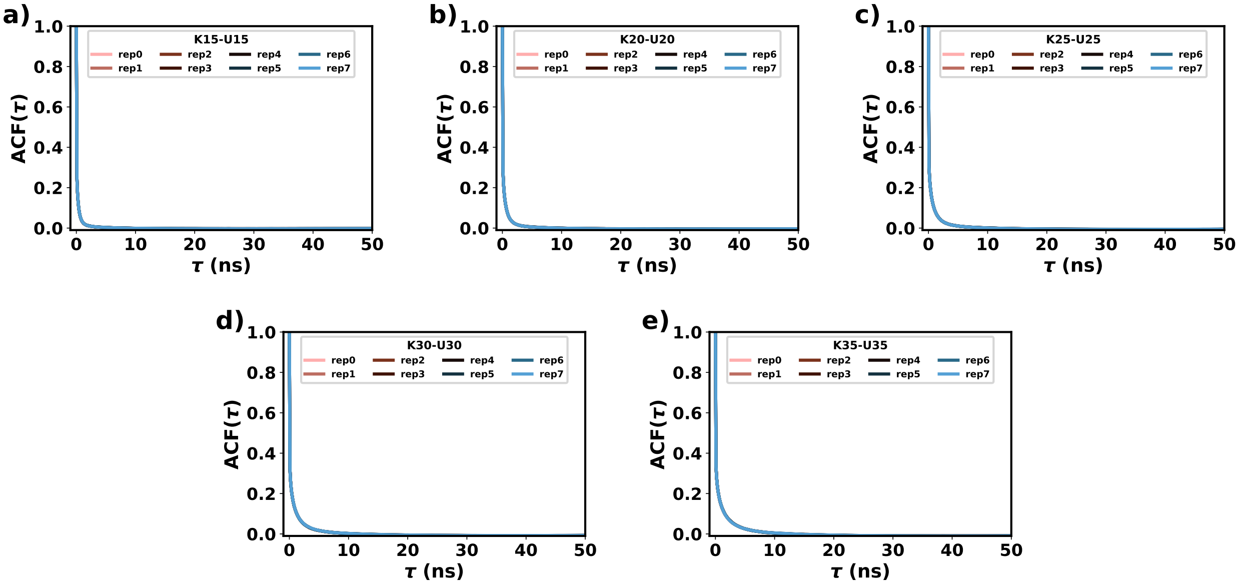


Figure S10: Replicate node connectivity ACFs for **a)** K15–U15, **b)** K20–U20, **c)** K25–U25, **d)** K30–U30, and **e)** K35–U35.
